# The Rift Valley Fever Virus Envelope Assembles as an Unambiguous Jigsaw Puzzle

**DOI:** 10.64898/2026.12.02.770637

**Authors:** Fanny Ott, Märit-Runa Jönsson, Yuliia Mironova, Clara A. Feldmann, Linda E. Franken, Rene Rosch, Ulrike Laugks, Martin Eiden, Benjamin Lamp, Friedemann Weber, Vojtěch Pražák, Kay Grünewald, Jan Hellert

## Abstract

Rift Valley fever virus (RVFV) is a mosquito-borne zoonotic pathogen that causes severe disease in livestock and humans. The virions are decorated with envelope glycoprotein capsomers arranged in an icosahedral lattice. It has remained unclear how equidistant placement of the 12 pentamers is coordinated during virus assembly when all 110 interspersing hexamers have virtually the same sixfold symmetric shape. Here we show by electron cryo-tomography that intracellular RVFV assembly occurs with an immature envelope structure that is different from mature virions. In the immature state, the three positionally distinct classes of hexamers within the icosahedral lattice have only twofold or threefold symmetry, which renders their chemical environments unique, thus implying an unambiguous assembly mechanism. In addition to the immature capsomers on the convex budding virus particles, we also identify envelope precursors on the concave side of small Golgi-derived vesicles, indicating that capsomers alone do not induce convex envelope curvature. Our study explains compliance of a *T* = 12 icosahedral viral envelope with the Caspar/Klug model of structural quasi-equivalence. It also reveals convergent evolution with the assembly strategy of tailed bacteriophages.

## Introduction

RVFV is classified by the WHO as a prototype pathogen with a high risk of causing a public health emergency of international concern^1^. Clinical manifestations in humans include haemorrhagic fever, renal failure, partial blindness, encephalitis and miscarriage. The case fatality rate is approximately 20% among hospitalized patients^2,3^. RVFV is a re-emerging threat in sub-Saharan Africa and the Arabian Peninsula with an expanding geographical range, as transmission-competent *Aedes* and *Culex* mosquitoes populate new habitats in the course of climate change. Efforts are being made to develop vaccines and antivirals for human medicine^4–9^. Beyond its pathogenicity in humans, RVFV causes nearly 100% abortion and high mortality rates in ruminants, which raises major socio-economic problems in developing countries where livestock farming and trade play important economic roles^10,11^.

RVFV is a tri-segmented, single-strand RNA virus with mixed negative-sense and ambisense coding strategy^12^. The genome segments are covered with the viral nucleoprotein (N) to form a suitable template for the viral RNA-dependent RNA polymerase (L). Together, these components constitute functional ribonucleoprotein (RNP) complexes. New virus particles form when RNPs acquire an envelope consisting of a lipid bilayer that is densely decorated with two viral trans-membrane glycoproteins: the class II membrane fusion protein Gc, which catalyses fusion of the viral envelope with a host membrane during entry, and its molecular chaperone Gn, which is thought to regulate this process in time and space^13^. On the mature viral envelope, heterodimers of these two glycoproteins are arranged in hexameric and pentameric capsomers, which form an icosahedral shell with a triangulation number of *T* = 12 ^14,15^. Fluorescence and electron microscopy studies suggested that new virus particles acquire their envelope on intracellular Golgi-derived membranes, but the mechanistic details of this process are unknown^16–18^.

To gain mechanistic insight into RVFV assembly, we inspected viral assembly sites in infected mammalian cells by electron cryo-tomography (cryo-ET). Within these viral factories, we found preassembled glycoprotein capsomers on Golgi-derived membranes, suggesting that these capsomers – and not single heterodimers – constitute the building blocks for envelope assembly. Their presence on the concave, inner surfaces of small cytosolic vesicles however implies that capsomers alone do not induce the positive membrane curvature required for budding, consistent with a critical role for the RNPs. Furthermore, the glycoprotein arrangement of newly assembled intracellular RVFV envelopes differs from the mature glycoprotein lattice of secreted virions. The arrangement in the immature lattice implies a mechanism for unambiguous assembly of the *T* = 12 icosahedron with pronounced structural quasi-equivalence among three positionally distinct classes of hexameric capsomers.

## Results

### RVFV remodels the Golgi apparatus

Previous studies have shown that the structural proteins N, L, Gn and Gc of RVFV or related viruses colocalize with Golgi markers in infected cells^17,19–21^. We reproduced this finding with RVFV-infected Vero cells 16 h after infection using immunofluorescent staining of the envelope glycoprotein Gn or the nucleocapsid protein N in combination with a GFP-tagged polypeptide N-acetylgalactosaminyltransferase 2 as a live Golgi marker (**Fig. 1a,b**).

**Fig. 1.**
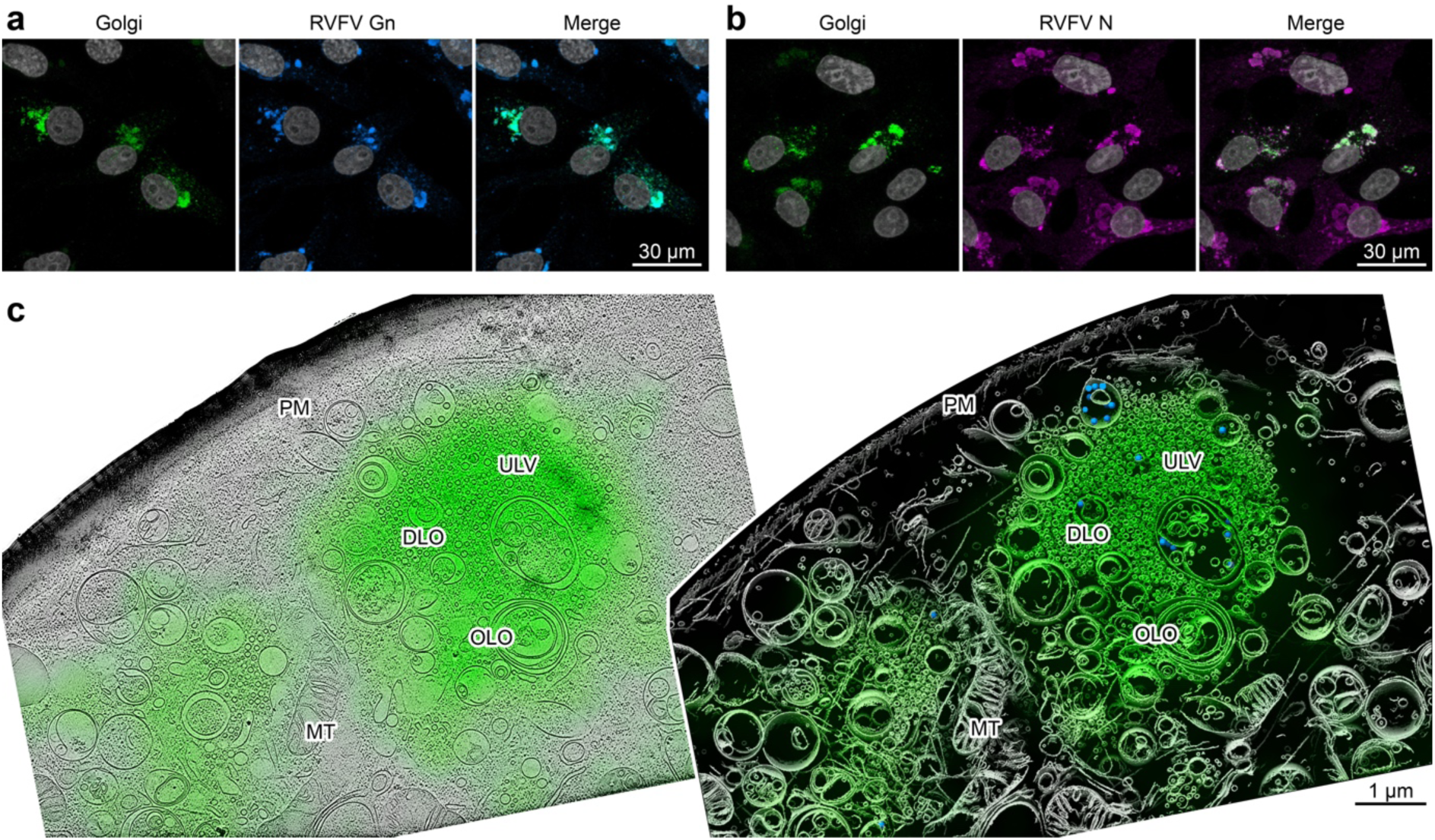
RVFV remodels the Golgi apparatus of infected Vero cells 16 h after infection. **a)** Colocalisation of a live Golgi marker (baculovirus-transduced GFP-tagged polypeptide N-acetylgalactosaminyltransferase 2) with immunofluorescently stained RVFV envelope glycoprotein Gn; DAPI in grey. **b)** Colocalisation of the same live Golgi marker with immunofluorescently stained RVFV nucleoprotein N; DAPI in grey. **c)** Correlative light and electron cryo-microscopy (cryo-CLEM) using the live Golgi marker in green as an indicator for viral assembly sites. Left: virtual slice through an electron cryo-tomogram. Right: three-dimensional rendering of membranes and microtubules in the entire tomogram of the lamella. Budding virus particles were manually identified and are highlighted in blue. Annotation indicates examples for: small unilamellar vesicles (ULV), large double-lamellar organelles (DLO), large oligolamellar organelles (OLO), mitochondria (MT), and the plasma membrane (PM). The orientation of the tomographic tilt axis was horizontal. Preparation of this sample is detailed in **Extended Data Fig. 1a**.

Consistent colocalization of the viral proteins with our Golgi marker encouraged us to next utilize the Golgi marker for indirect identification of viral factories by correlative light and electron cryo-microscopy (cryo-CLEM) on lamellae of vitrified infected cells, thus avoiding chemical fixation and the structurally detrimental permeabilization required for immunofluorescent staining (**Extended Data Fig. 1a**). This experiment revealed that, 16 h after infection, Golgi compartments are remodelled into clusters of approximately spherical membrane structures that can be roughly categorized into two classes: large double- or oligolamellar organelles with diameters ranging approximately from 0.3 µm to 1.5 µm, and small unilamellar vesicles with diameters mostly below 0.1 µm (**Fig. 1c**). Budding virus particles can be identified in the lumen of both classes of membrane structures.

To ascertain that the remodelling is not artificially induced by Golgi marker expression, we also imaged samples without the Golgi marker by cryo-ET. Viral factories in these untransduced samples show the same morphology as in the presence of the Golgi marker (**Extended Data Fig. 1b-f**). They occasionally contain uninfected-like Golgi stacks (**Fig. 2a**), whereas the large oligolamellar organelles within the viral factories likely represent curled Golgi stacks (**Fig. 2b**) and the large double-lamellar organelles may represent individual curled Golgi cisternae (**Fig. 2c**). All membrane structures of the viral factories are embedded in a matrix of disordered filamentous material that we tentatively interpret as consisting at least partially of viral RNP (**Fig. 2**). Its irregular structure is consistent with the string-like, nonhelical appearance of RVFV RNP prepared from virions^22^.

**Fig. 2.**
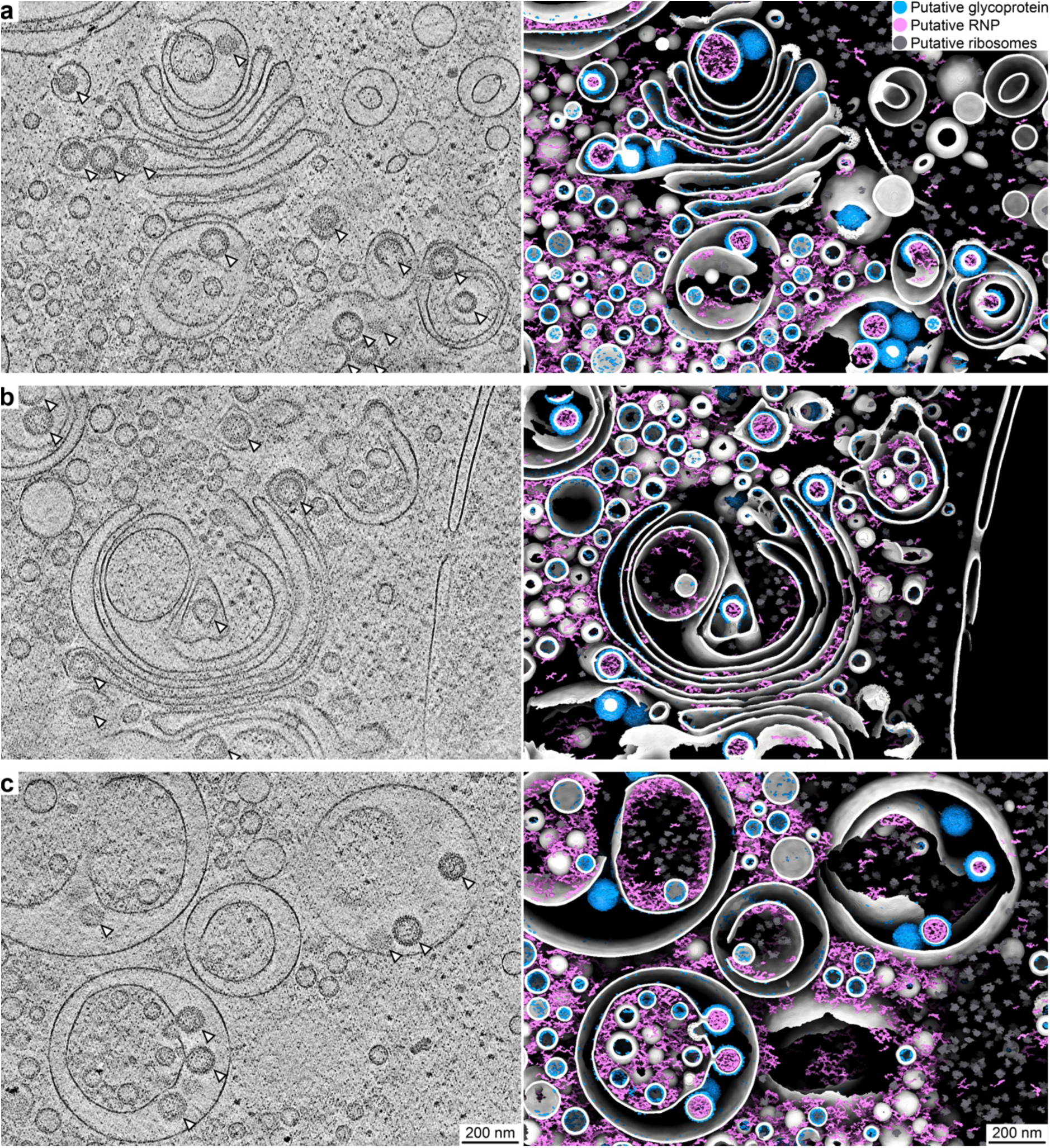
RVFV assembly sites of infected Vero cells. **a-c)** Gallery of Golgi-derived membrane structures harbouring RVFV budding intermediates of approximately 110 nm diameter. Left: virtual slices through electron cryo-tomograms. Arrowheads indicate immature envelopes. Right: three-dimensional renderings of the tomograms. The broader cellular context of these fields of view is shown in **Extended Data Fig. 1b-d**. The orientation of the tomographic tilt axis was horizontal. We indicate the tilt axis orientation for all our tomography images, because of the inherent anisotropy in single-tilt tomograms: structural features of a specimen that are aligned both in parallel with the tilt axis and perpendicular to the specimen plane are represented with highest contrast, whereas features perpendicular to the tilt axis or parallel to the specimen plane tend to be less clearly discernible^67^. It is therefore important to note that, for example, seemingly discontinuous membranes in our 3D renderings most certainly do not represent physical membrane rupture but instead reflect a systematic limitation of cryo-ET imaging.

In addition to Vero (African green monkey kidney) cells, we also investigated RVFV-infected SW13 (human adrenal gland) cells (**Extended Data Figs. 2** and **1e,f**). Vero cells are particularly suited for high-titre virus production because of their interferon production deficiency^23^. They were chosen for this study to enrich the structures of interest as much as possible. SW13 cells are interferon production competent but are insensitive to interferon γ^24,25^. They are typically used for high-titre nairovirus production^26^ and were chosen here with the intent to later compare our present results with nairovirus assembly. RVFV factories were overall smaller in SW13 cells (**Extended Data Fig. 1e,f**), with a larger proportion of intact Golgi stacks and fewer small unilamellar vesicles compared to Vero cells. Despite these kinetic differences in cellular remodelling, all other findings from this study are consistent between the two cell lines.

### Intracellular RVFV envelopes have a loosely packed glycoprotein coat

Under the simplified assumption of perfect icosahedral architecture, the glycoprotein coat of mature RVFV virions consists of 12 pentameric and 110 hexameric capsomers, all composed of heterodimers of the two envelope glycoproteins Gn and Gc^14,15^. Despite being chemically identical, the hexamers can be further categorised by their distinct positions in the icosahedral lattice: hexamers of class 1 surround the pentamers near the vertices, hexamers of class 2 lie on the twofold symmetry axis, and hexamers of class 3 lie on the threefold symmetry axis. On mature virions, these three classes of hexamers are structurally highly similar to each other. All of them display almost perfect sixfold symmetry, which gives them a barrel- or ring-like appearance at low resolution^15^.

Electron cryo-tomograms inherently suffer from a low signal-to-noise ratio. To increase the signal-to-noise ratio for the intracellular viral envelopes within the viral factories (arrowheads in **Fig. 2**), we calculated a sub-tomogram average structure reaching a resolution of 27 Å (**Fig. 3a** and **Extended Data Fig. 3a**). In contrast to mature envelopes, the hexamers on these immature envelopes are not nearly hexagonal but distorted: hexamers of classes 1 and 2 are significantly skewed along one direction, whereas hexamers of class 3 have a triangular shape (compare **Figs. 3a** and **3b**). Flexible fitting of molecular glycoprotein ectodomain models into our experimental structure demonstrates that glycoprotein packing in the immature envelope is less dense than in the mature envelope, showing multiple gaps between Gn protomers in the capsomers’ membrane-distal crown region (**Fig. 3c**).

**Fig. 3.**
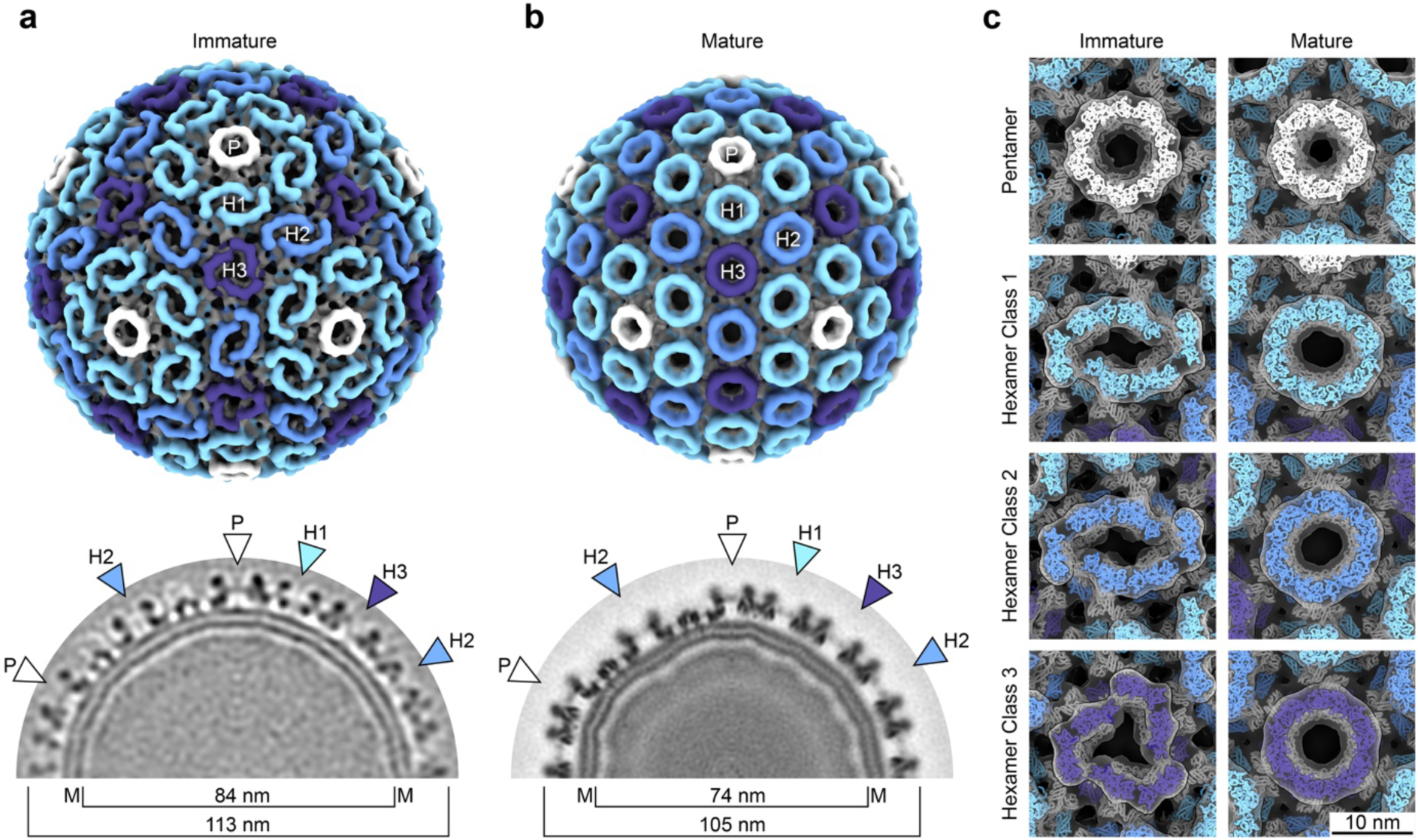
Structural maturation of the RVFV envelope. **a)** Average structure of the immature envelope from within infected cells. Top: surface rendering. Bottom: diametral cross-section. P: pentamer; H1: class 1 hexamer in an asymmetric position; H2: class 2 hexamer on the twofold symmetry axis; H3: class 3 hexamer on the threefold symmetry axis; M: membrane. **b)** Single-particle cryo-EM structure of the mature envelope^15^ (EMD-4197). **c)** Flexible fitting of molecular models of the Gn/Gc ectodomain heterodimer into the density maps, restrained to the resolution of the experimental structures. Gn is shown in white or in shades of blue, depending on the class of capsomer; Gc is shown in grey. Surface renderings of the mature envelope were filtered to a resolution comparable to our structure of the immature envelope.

The relatively loose packing of the immature glycoprotein lattice compared to the mature lattice is consistent with the approximately 8% wider diameter of the immature envelope (compare **Figs. 3a** and **3b**). Assuming again perfect icosahedral symmetry, we estimated the total membrane areas of the immature and the mature envelopes to be 25·10^3^ nm^2^ and 20·10^3^ nm^2^, respectively. This implies a loss of approximately 20% in membrane area during maturation. Accordingly, the enclosed volume of the envelope shrinks by approximately 30% during maturation, from 310·10^3^ nm^3^ to 210·10^3^ nm^3^. We confirmed that the few mature virions in our tomograms match the dimensions of a previously published reference structure that we used here for our measurement^15^ (**Extended Data Fig. 3b**). This reference structure had been obtained from purified virions secreted from Vero cells.

### RVFV envelope precursors can adopt negative membrane curvature

To also visualise envelope precursors prior to incorporation into budding virus particles, we examined the small unilamellar vesicles within viral factories. Most of these vesicles have a smooth outer surface without prominent protein decoration, but their concave, inner surface is lined with ring-like protein densities (**Fig. 4a**). To increase the signal-to-noise ratio of these rings, we again calculated a sub-tomogram average structure reaching a resolution of 25 Å (**Fig. 4B** and **Extended Data Fig. 3c**). This average conspicuously resembles a recently published high-resolution structure of the RVFV Gn/Gc hexamer purified from transfected mammalian cells^27^. We thus interpret the rings as preassembled capsomers of concave envelope precursors. Notably, the vesicles containing these capsomers range between 50 nm and 100 nm in diameter, implying that their curvature is on average markedly sharper than that of immature envelopes (**Fig. 4c**). Flexible fitting of molecular glycoprotein ectodomain models reveals that the capsomers’ membrane-proximal floor region is packed more tightly in the concave envelope precursors (**Fig. 4d**) than in the convex envelopes of immature or mature virus particles (**Fig. 4e,f**). Specifically, a direct contact between domain C of Gn and domain I of Gc in the envelope precursor breaks upon invasion of a neighbouring capsomer when the membrane curvature turns convex (arrowhead in **Fig. 4e,f**).

**Fig. 4.**
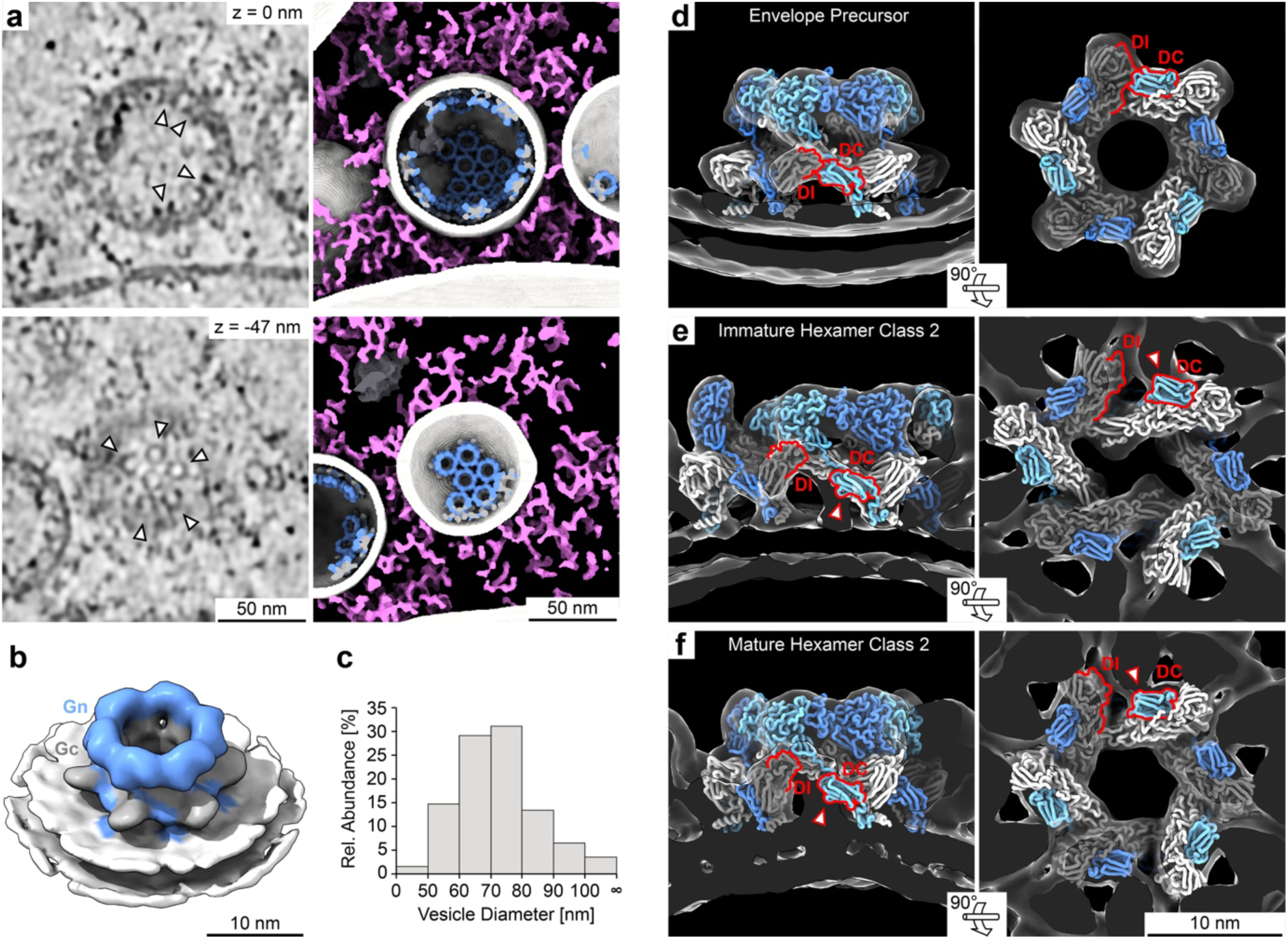
RVFV envelope precursor structure. **a)** A unilamellar vesicle with envelope precursors. Left: two virtual slices through an electron cryo-tomogram at the indicated relative z heights. Arrowheads indicate clearly recognisable capsomers. Right: three-dimensional rendering of the tomogram with the average structure of the envelope precursor plotted back to positions of the individual capsomers used for averaging. Gn in blue; Gc in grey; putative viral RNP in magenta. The orientation of the tomographic tilt axis was horizontal. **b)** Sub-tomogram average of a hexameric envelope precursor with Gn in blue and Gc in grey. **c)** Size distribution of all unilamellar vesicles carrying envelope precursors from the three tomograms shown in Fig. 2 (*N* = 306). **d)** Side and bottom views of the hexameric envelope precursor. **e)** Side and bottom views of the immature class 2 hexamer. **f)** Side and bottom views of and the mature class 2 hexamer^15^ (EMD-4197). Molecular models of the Gn/Gc ectodomain heterodimer were placed into the density maps **(d-f)** by flexible fitting restrained to the resolution of the experimental structures. Gn ectodomains are shown in alternating shades of blue; Gc ectodomains are shown in alternating shades of grey. In one protomer each, domain C (DC) of Gn and domain I (DI) of Gc are outlined in red to emphasise their relative positions in the different structures. Arrowheads **(e,f)** indicate a contact between domain C and an adjacent capsomer.

### Membrane scission is a kinetic bottleneck in RVFV budding

All assembly stages of RVFV particles typically occur in large double- or oligolamellar membrane organelles (**Fig. 5a-c**) but occasionally also in small unilamellar vesicles (**Fig. 5d-f**). In the double- or oligolamellar organelles, budding intermediates protrude predominantly – but not exclusively – from the slightly convex surfaces of the second membrane layer, as counted from the outer perimeter (**Fig. 2c** and **5a,b**). All virus buds contain RNP.

**Fig. 5.**
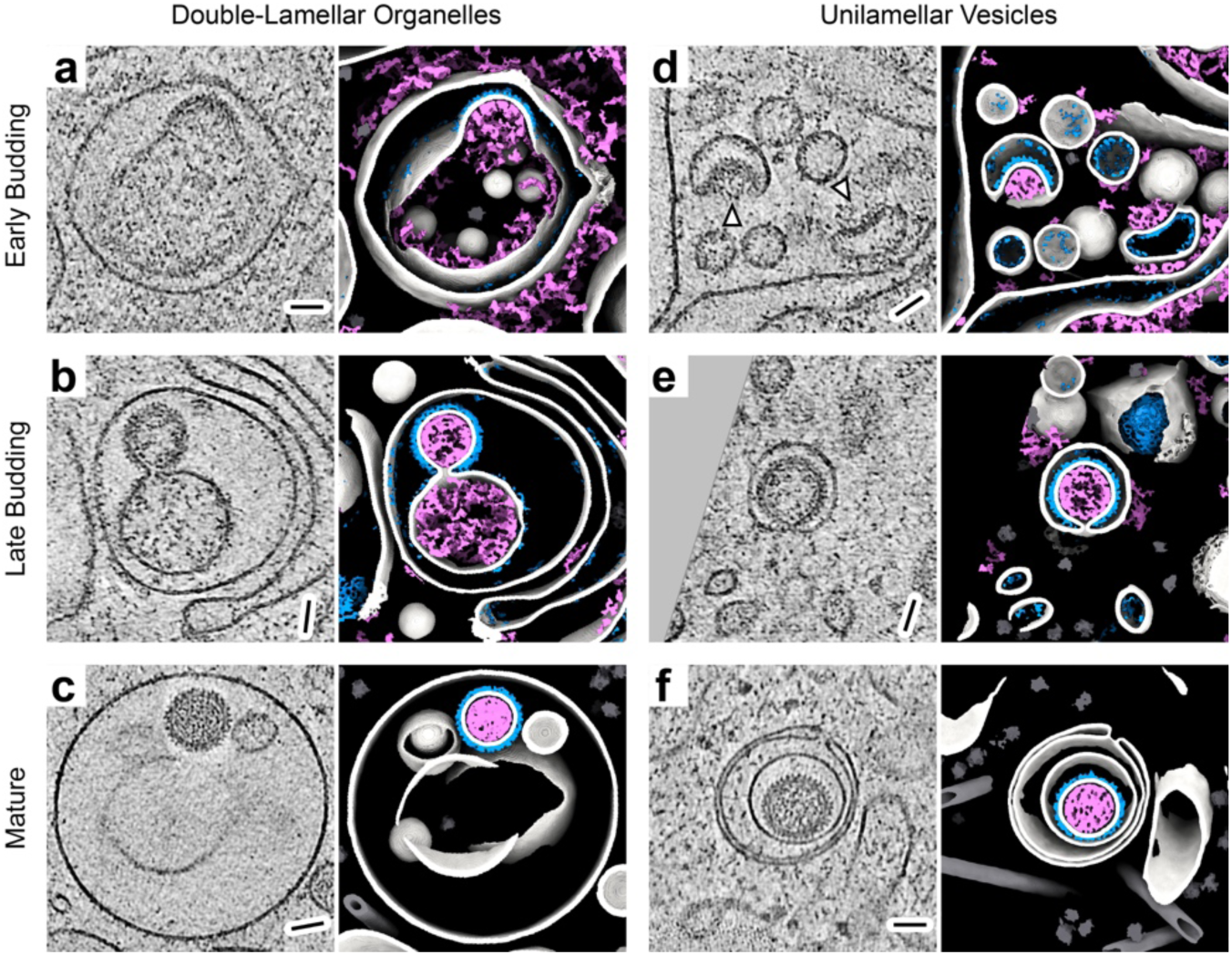
RVFV assembly stages. **a)** Early budding intermediate at the inner membrane of a double-lamellar vesicle. **b)** Late budding intermediate at the inner membrane of a double-lamellar vesicle. **c)** Mature virus particle in an oligovesicular vesicle. Note that this particle may conceptually also be in the process of entry. **d)** Two early budding intermediates at small unilamellar vesicles (arrowheads). **e)** Late budding intermediate in a small unilamellar vesicle. **f)** Mature virus particle in a small unilamellar vesicle under phagophore attack. Note that this particle may conceptually also be in the process of entry. Virtual slices through electron cryo-tomograms are presented next to three-dimensional renderings of the tomograms. Putative viral glycoprotein in blue; putative viral RNP in magenta; putative ribosomes and microtubules in grey. Orientations of ‘Dancing scale bars’ of 50 nm length indicate the orientations of the respective tomographic tilt axes.

Most of these budding intermediates are almost complete, retaining only a narrow neck that connects them to their parental membrane (**Fig. 6a**). Under the assumption of a steady-state assembly equilibrium at 16 h after infection, this accumulation of late budding stages suggests that membrane scission is a rate-limiting step. The budding necks were structurally too diverse for averaging, but we could map their positions into close vicinity of the five-fold symmetry axis of the average glycoprotein lattice (**Fig. 6b** and **Extended Data Fig. 4**).

**Fig. 6.**
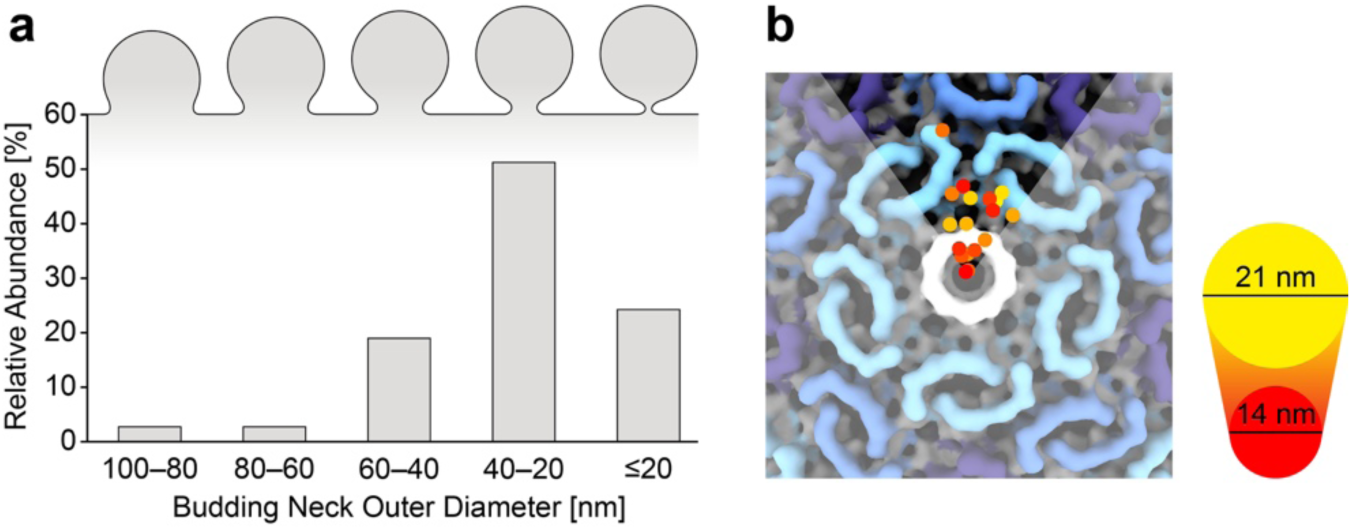
Budding neck analysis of assembly intermediates. **a)** Budding neck diameter distribution among immature envelopes (*N* = 74). b) ‘Confetti volcano plot’ showing centre positions of only the narrowest budding necks relative to the top sector of the average vertex structure (*N* = 18). The colour key to the right indicates the outer diameters of these necks. A gallery of the individual particles is provided in **Extended Data Fig. 4**.

Among the 212 envelopes in our dataset only four belonged to mature virions, as characterized by their reduced diameter of only ∼105 nm, a condensed RNP core, and hexagonal rather than distorted glycoprotein capsomers on their surface (**Extended Data Fig. 3b**). These few mature virions were located either in putative plasma membrane invaginations or in smooth cytoplasmic vesicles and hence are possibly in the process of entry rather than egress (**Fig. 5c,f**).

## Discussion

We found that RVFV factories consist of Golgi-derived large double- or oligolamellar organelles and small unilamellar vesicles that harbour the viral envelope glycoproteins and are embedded in disordered filamentous material likely consisting of viral RNP. Interaction between the cytosolic tails of glycoprotein Gn with RNP^28^ may create non-covalent crosslinks between adjacent vesicles to locally confine them and thus disturb normal membrane homeostasis of the Golgi apparatus. The small unilamellar vesicles probably accumulate because they are hindered from reaching their target destination in what is likely retrograde transport commissioned by the Golgi retention signal of Gn^29^. Since most of them are smaller than the viral envelope (**Fig. 4c**), formation of a complete envelope would require them to fuse either with each other or with larger membrane structures. Interaction between Gn and RNP may additionally contribute to the observed curling of Golgi cisternae (**Fig. 2b**). Golgi remodelling may also result from a change in cellular lipid composition, as was shown to be induced by the closely related Uukuniemi virus^30^. Perturbance of normal cellular sphingomyelin metabolism or anoxia have previously already been associated with an onion-like Golgi phenotype reminiscent of the distorted Golgi stacks in RVFV infection^31,32^.

Glycoprotein capsomers on their own do not seem to induce the convex curvature of the viral envelope, as they can also populate the concave membrane surfaces of small unilamellar vesicles (**Fig. 4a**). The absence of RNP-free virus buds in our dataset suggests that specific RNP binding is required to induce convex curvature. This notion is supported by the finding that cells expressing the viral glycoproteins do not secrete virus-like particles unless they also express RNP^33^.

The regular glycoprotein lattice on the mature viral envelope raised the question of how the 12 pentamers are placed equidistantly among the 110 hexamers to assemble a closed icosahedron. Postulated by Caspar and Klug in 1962, the concept of quasi-equivalence offers a general explanation for self-assembly of icosahedral protein shells with triangulation numbers greater than one: even among chemically identical building blocks, unique structural differences in the interfaces between neighbouring capsomers render the assembly process unambiguous ^34^. However, the sixfold symmetric hexamers on the mature RVFV envelope, as well as the lateral interactions between them, appear to have virtually identical topology, irrespective of their position in the icosahedral lattice^15^ (**Fig. 3b,c**). The minor structural differences among the three classes of hexamers on mature virions are unlikely to account for robust assembly of the *T* = 12 icosahedral lattice on a fluid lipid bilayer. If the sixfold symmetric hexamers of mature virions had to be the tiles for envelope assembly, they might as well assemble into icosahedra of aberrant sizes or even into planar or tubular hexagonal arrays much larger than the triangular facet of the *T* = 12 icosahedron.

We here suggest a solution to this problem by demonstrating that the hexamers of newly forming intracellular RVFV particles are indeed not nearly sixfold symmetric but considerably distorted (**Fig. 3a,c**). Depending on their positions in the icosahedral lattice, they have either only twofold or threefold symmetry, likely adopted by induced fit. This gives each symmetrically equivalent capsomer a unique chemical environment, suggesting that the RVFV envelope assembles as an unambiguous jigsaw puzzle. The enthusiastic reader is invited to further explore this observation on our simplified paper models of the two envelope states (**Extended Data Fig. 5**).

A similar assembly strategy is also employed by the capsids of herpesviruses (*T* = 16) or tailed bacteriophages such as HK97 (*T* = 7), both of which also possess a special portal vertex for genome packaging^35^. Hexamers in the immature procapsids of these viruses also have a distorted shape, allowing for unique interactions among neighbouring capsomers during unambiguous self-assembly. Upon maturation, the distorted hexamers rearrange to adopt nearly perfect sixfold symmetry^36,37^ (**Extended Data Fig. 6a,b**). The capsids of herpesviruses and tailed bacteriophages share a common origin in evolution^38^, but they are unrelated to the envelope glycoproteins of RVFV. Yet, their common assembly strategy poses an example of convergent evolution, where the same mechanistic principle has independently evolved more than once in nature.

Other icosahedral viruses that do share common evolutionary ancestry with the envelope glycoproteins of RVFV are alphaviruses and orthoflaviviruses^39^. The envelopes of both groups have lower triangulation numbers than RVFV and are therefore intrinsically less prone to aberrant assembly. Alphaviruses have *T* = 4 symmetry with only one class of hexamer that adopts a slightly distorted shape during envelope assembly at the plasma membrane and retains this shape after membrane scission^40^ (**Extended Data Fig. 6c**). Orthoflaviviruses do not assemble as canonical Goldberg polyhedra and can be seen as having *T* = 1 symmetry, although their number of building blocks corresponds to *T* = 3 in other systems^41^. Orthoflavivirus envelopes assemble on ER-derived membranes and undergo dramatic structural changes during maturation^42,43^; yet each structurally unique building block has a clearly distinct chemical environment in both the immature and the mature form, supporting unambiguous assembly (**Extended Data Fig. 6d**). Occasionally however, both, alphaviruses and orthoflaviviruses, were also found to assemble smaller virus-like particles with accordingly different icosahedral architectures^44–46^.

In RVFV, the structural transition from the loosely packed immature to the compact mature conformation is accompanied by an envelope contraction with an estimated 20% loss in membrane area (**Fig. 3a,b**). Most of the intracellular envelopes in our sample are immature, and none of these immature virus buds can be identified as having already separated from their host membranes. The few mature virions in our sample may well be in the process of entry rather than egress (**Fig. 5c,f**). It is thus likely that maturation takes place at a late stage of virus release, possibly upon exposure to the physicochemical environment of the plasma membrane. One explanation for the reduction in membrane area might be that rearrangement of the glycoprotein lattice coincides with a reflux of lipids from the envelope to the host membrane before membrane fission concludes. Potential triggers for this process would include differences in lipid composition between membranes of the secretory pathway and the plasma membrane^47^ or the rising pH upon transition from the intracellular to the extracellular space^48^. Once matured, however, the envelope conformation of secreted virions cannot be reversed by treatment with pH 6 nor pH 5 ^14,15^. Interestingly, the closely related but tick-borne Uukuniemi virus, which is often used as a non-pathogenic laboratory model for RVFV, appears to at least partially retain its loosely packed glycoprotein lattice with distorted hexamers after release from BHK-21 cells^30,49^.

While the mechanism and the function of RVFV envelope maturation remain to be better understood, our present study advances our conceptual understanding of the assembly process. Our description of the immature RVFV envelope highlights the structural versatility of the glycoprotein lattice, which may be exploited for future therapeutic targeting of transient epitopes, as previously demonstrated for alphaviruses^50^. Moreover, our observation that a common assembly strategy for icosahedral protein cages with many more hexamers than pentamers is shared between evolutionarily unrelated systems suggests a strong selective advantage for the unambiguous jigsaw puzzle. This strategy may therefore also prove useful in future nanobiotechnological designs of artificial cargo containers^51^.

## Methods

### Cell culture

Vero cells (African green monkey kidney epithelium; ATCC: CCL-81) and SW13 cells (human adrenal gland/cortex carcinoma epithelium; ATCC: CCL-105) were cultured in Dulbecco’s Modified Eagle Medium (DMEM), high glucose (Thermo Fisher Scientific; Cat.No: 11965092) with 1x GlutaMAX supplement (Thermo Fisher Scientific; 35050038) and 10% FBS Superior (Merck; S0615) in 5% CO_2_ at 37°C. For passaging, cells were washed with Dulbecco’s phosphate buffered saline (Merck; D8537), dissociated with TrypLE Express Enzyme (Thermo Fisher Scientific; 12605010) and diluted in fresh culture medium.

### Virus stock

For RVFV MP-12 stock amplification, 90% confluent Vero cells (ATCC: CCL-81) in DMEM with 1x GlutaMAX supplement and 2% FBS were infected with RVFV MP-12 at a multiplicity of infection of 0.005 plaque-forming units per cell. Culture supernatant was harvested four days after infection. Aliquots were flash-frozen in liquid nitrogen and stored in the vapour-phase of a liquid nitrogen Dewar. After thawing, titration in a plaque assay on Vero cells revealed a virus concentration of 10^7^ plaque-forming units per millilitre.

### Generation of monoclonal antibody 10G11

Recombinant N protein was expressed from a pET28a vector encoding full-length N (245 aa) of RVFV strain MP-12 (GenBank: AF134530.1) fused to a C-terminal hexahistidine tag. The recombinant protein was purified to homogeneity by immobilized metal affinity chromatography (IMAC) followed by size-exclusion chromatography (SEC) and used for immunization of three BALB/c mice by a commercial provider (Davids Biotechnologie GmbH, Regensburg, Germany). Mice received five immunizations before splenocytes from hyperimmune animals were fused with SP2/0-Ag14 myeloma cells. Hybridomas were selected in hypoxanthine-aminopterin-thymidine (HAT) medium and screened by indirect enzyme-linked immunosorbent assay (ELISA) using recombinant RVFV N protein. Hybridoma clone 10G11 was subcloned twice by limiting dilution to ensure monoclonality and stability prior to cryopreservation. The antibody was isotyped as IgG1. Antibody specificity was confirmed by immunofluorescence and Western blot analysis using RVFV MP-12-infected and mock-infected Vero cells. Clone 10G11 specifically stained infected cells by immunofluorescence and detected a single protein of approximately 27 kDa in infected cell lysates by Western blot, whereas no signal was observed in mock-infected controls.

### Immunofluorescence sample preparation and microscopy

Cells were sparsely seeded into a glass-bottom 18-well µ-Slide (ibidi; 81817) and were allowed to adhere in DMEM with 1x GlutaMAX supplement and 2% FBS. After 3 h of incubation, they were transduced with 8 µL per well of CellLight Golgi-GFP BacMam 2.0 (Thermo Fisher Scientific; C10592). This recombinant baculovirus expresses GFP-tagged human polypeptide N-acetylgalactosaminyltransferase 2 as a Golgi marker and does not replicate in mammalian cells. After 3 h of incubation with the BacMam 2.0, the medium was exchanged for 40 µL per well of RVFV MP-12 at a concentration of 10^7^ plaque-forming units per millilitre, resulting in a multiplicity of infection well above 1. Samples were incubated for another 16 h before fixation.

Samples were fixed with 4% formaldehyde in PBS at room temperature for 15 min. The reaction was stopped by washing twice with 50 mM ammonium chloride in PBS. Following 10 min of permeabilization with 0.5% Triton X-100 in PBS, samples were incubated for 45 min with primary antibodies in PBS with 3% bovine serum albumin and 0.05% Triton X-100. Primary mouse monoclonal antibodies were Gn_3 at a dilution of 1:20 for Gn^52^ or 10G11 at a dilution of 1:5 for N. Samples were next washed three times with PBS and then incubated for 45 min with polyclonal goat anti-mouse Alexa Fluor 647 secondary antibody (Biozol; JIM-115-605-164) at a dilution of 1:200 together with 1 µg/mL DAPI in PBS with 3% bovine serum albumin and 0.05% Triton X-100. Finally, samples were washed three times with PBS.

Imaging was performed on a SP8 confocal microscope (Leica) with an HC PL APO 63x/1.40 OIL CS2 objective. Image stacks with an X/Y pixel spacing of 0.24 µm and a Z spacing of 0.3 µm were used for maximum intensity projection in the Leica Application Suite X (LAS X).

### Cryo-ET sample preparation

Samples for structural analyses were prepared as previously described^53^: Cryo-EM grids (Quantifoil R 1/4 SiO_2_ Au 200 mesh) were negatively charged for 30 s at 25 mA in a glow discharger (Quorum GloQube Plus) and subsequently functionalized for cell attachment by adsorption of fibronectin from a 10 μL drop with a concentration of 50 μg/mL in PBS for 30 min. Grids were washed by brief submersion into culture medium to remove excess fibronectin and were then placed into a chambered coverslip (µ-slide 2-well co-culture, Ibidi; 81806) holding 40 µL culture medium per cavity.

Cells were grown to 50% – 70% confluency in a T25 tissue culture flask. Following enzymatic dissociation, cells were gently pelleted by centrifugation for 3 min at 300 x g and resuspended in DMEM with 2% FBS and 1x GlutaMax to a density of 4 x 10^4^ cells/mL. To remove cell clumps, the suspension was passed through a 70 µm nylon cell strainer (Corning; 431751) and single cells were then seeded onto the functionalized grids, aiming for an average of 1 or 2 cells per grid square. The distribution of cells was examined on a wide-field light microscope. After an adhesion period of 1 h, cells intended for cryo-CLEM were transduced with 8 µL per cavity of CellLight Golgi-GFP BacMam 2.0 (Thermo Fisher Scientific; C10592). After 2 h of incubation with the BacMam 2.0 – or 3 h after seeding for the untransduced samples – the medium was exchanged for 40 µL per cavity of RVFV MP-12 at a concentration of 10^7^ plaque-forming units per millilitre, resulting in a multiplicity of infection well above 1. Samples were incubated for another 16 h before vitrification in a liquid mixture of 63% propane and 37% ethane (v/v) near the boiling temperature of liquid nitrogen using a custom-made plunge freezer for manual blotting manufactured by the Department of Biochemistry of the Max Planck Institute, Martinsried, Germany^53,54^. The cryo-EM grids were mounted into stabilizing metal rims (FIB AutoGrids, Thermo Fisher Scientific) and stored under liquid nitrogen until further processing.

Using the Aquilos 2 cryo-FIB-SEM (Thermo Fisher Scientific), vitrified cells were thinned to lamellae of 80 to 290 nm thickness. Final polishing was done at a gallium ion current of 30 pA with an accelerating voltage of 30 kV.

### Cryo-ET data acquisition

Cryo-ET was done on a Titan Krios G3 or a Titan Krios G3i electron cryo-microscope (Thermo Fisher Scientific) operating at an accelerating voltage of 300 kV, equipped with a field emission gun (X-FEG), a Gatan Bioquantum energy filter operated in zero energy loss mode and a slit width of 20 eV, and a Gatan K3 direct electron detector. Tilt series were recorded using SerialEM^55^ with a cumulative dose of approximately 110 e^−^ Å^-2^ in a dose-symmetric manner^56^, typically between −60° and +60° about a pre-tilt angle perpendicular to the milling angle with a tilt increment of 3°, and a defocus of approximately −3 µm at 26,000x nominal magnification, resulting in a nominal pixel spacing of 3.336 Å px^-1^ (Krios G3) or 3.356 Å px^-1^ (Krios G3i).

### Tomogram preparation and segmentation

Tilt series were aligned either by automated patch tracking in AreTomo^57^ or by manual tracking of dense fiducials originating from the protective organo-platinum coating applied through the gas injection system prior to FIB milling in IMOD eTomo^58^. All tomograms were reconstructed in IMOD eTomo.

For 3D renderings of the tomograms, membranes were segmented in MemBrain^59^, and all other features were segmented semi-automatically in Dragonfly 3D World version 2024.1 (Comet Technologies Canada Inc.).

### Sub-tomogram averaging

Sub-tomogram averaging was performed in IMOD PEET^60^.

700 vertices of immature envelopes were manually selected from 21 tomograms in IMOD. Initial averaging was done at four-fold binning with a pixel spacing of 13.424 Å px^-1^ until the average structure converged. The structure was further refined at two-fold binning with a pixel size of 6.712 Å px^-1^, applying five-fold symmetry as clearly detectable before and a soft-edge hemispherical tight mask (**Extended Data Fig. 3a**). Correct alignment of each sub-tomogram with the average was verified after plotting the average structure back to the individual sub-tomogram positions in the tomograms.

27 vertices of mature envelopes were manually selected from 3 tomograms in IMOD. Averaging was done at four-fold binning with a pixel spacing of 13.424 Å px^-1^, applying five-fold symmetry and a soft-edge hemispherical mask (**Extended Data Fig. 3b**).

215 well-defined envelope precursors were manually selected from two tomograms in IMOD and were averaged to create an initial reference. This reference was used to align an additional 1498 manually selected envelope precursors from nine tomograms at four-fold binning with a pixel spacing of 13.424 Å px^-1^, applying six-fold symmetry and a soft-edge spherical mask. To include neighbouring envelope precursors that had possibly been overlooked during manual selection, the number of sub-tomograms was further expanded by automatically generating six additional positions at equal spacing of 22 nm around each existing position along the membrane. All sub-tomograms were aligned, and duplicates were removed. The list of sub-tomograms was subsequently cleaned based on their cross-correlation coefficients with the average structure after applying a soft-edge tight mask on the glycoprotein ectodomains. Obviously misaligned sub-tomograms were also manually removed after plotting the average structure back to the individual sub-tomogram positions in the tomograms. The remaining 2798 envelope precursors were used to further refine the average structure at two-fold binning with a pixel size of 6.712 Å px^-1^, applying six-fold symmetry as clearly detectable before and a soft-edge tight mask on the glycoprotein ectodomains (**Extended Data Fig. 3c**).

All average structures – the envelope precursor, the immature envelope, and the mature envelope – were mildly sharpened for display in RELION PostProcess^61^ using a B-factor of −2500 Å^2^. Fourier shell correlation plots for resolution estimation were also generated in RELION PostProcess (**Extended Data Fig. 3**).

Measurements of the membrane area and the inner volume of our immature envelope structure and a previously published mature envelope structure of sufficient resolution^15^ (EMD-4197) were carried out in Dragonfly 3D World version 2024.1 (Comet Technologies Canada Inc.). Surfaces of manual membrane segmentations were determined using the Lindblad method^62^.

Atomic models of the Gn/Gc ectodomain heterodimer were generated in AlphaFold 3 ^63^ and were placed into the experimental densities for display by flexible fitting in Namdinator^64^ restrained to the resolution of the experimental structures with default settings.

### Cryo-CLEM

Using the Aquilos 2 cryo-FIB-SEM (Thermo Fisher Scientific), vitrified cells intended for cryo-CLEM were initially thinned to lamellae of 600 nm thickness (**Extended Data Fig. 1a**). The sample was then transferred to a Stellaris 8 confocal cryo-microscope (Leica). Confocal image stacks of the GFP signal in fluorescence mode and of the sample topology in reflection mode were acquired using a Power HyD S detector with an excitation wavelength of 473 nm through an HCPL APO 50x/0.90 objective with an X/Y pixel spacing of 43 nm and a Z spacing of 0.3 µm (**Extended Data Fig. 1a**). Maximum intensity projection was applied to the stacks using ImageJ^65^. After confocal cryo-microscopy, the sample was returned to the Aquilos 2 cryo-FIB-SEM for final thinning and removal of ice contamination that had accumulated on the lamellae during sample transfer at a gallium ion current of 30 pA with an accelerating voltage of 30 kV (**Extended Data Fig. 1a**). The lamella presented in **Fig. 1c** had a final thickness of 290 nm.

For tilt series acquisition, the sample was transferred to a Titan Krios G3i electron cryo-microscope. Low-magnification tilt series were recorded using a custom script^66^ in SerialEM^55^ in a bidirectional manner between −51° and +51° with a tilt increment of 3° at 4,800x nominal magnification (18.69 Å px^-1^) and a defocus of −170 µm.

Tomograms were reconstructed in IMOD eTomo^58^. The fluorescence signal was correlated in the GNU Image Manipulation Program (GIMP) using the lamella shape before and after polishing along with surrounding features as guiding marks. Membrane segmentation was done in Dragonfly 3D World version 2024.1 (Comet Technologies Canada Inc.).

## Acknowledgements

We thank Besim Berisha and Matthew Pickin for help with characterising mAb 10G11, Daven Vasishtan at University of Oxford (UK) for advice on sub-tomogram averaging, Martin Groschup at Friedrich-Loeffler-Institut (Germany) for advice on immunofluorescence staining, and Sarah Butcher at University of Helsinki (Finland) for inspiring discussion on HK97 maturation. This work was funded by the Deutsche Forschungsgemeinschaft (DFG, German Research Foundation) – 518614462 to J.H.; and SFB 1648/1 2024 – 512741711. L.E.F. was supported by a European Molecular Biology Organization (EMBO) long-term fellowship (ALTF356-2018). R.R. was supported by a Boehringer Ingelheim Fonds PhD fellowship. F.W. acknowledges contribution of funding from the European Union through the Horizon Europe funded CCHFVACIM project, Grant Agreement #101137033. K.G. acknowledges funding by the The Wellcome Trust grant 209250/D/17/Z) and by the Leibniz Association grants W6/2018 and W75/2022 (Leibniz Science Campus *InterACt*). Part of this work was performed at the Multi-User CryoEM Facility at the Centre for Structural Systems Biology, Hamburg, supported by the Universität Hamburg and DFG grant numbers (INST 152/772-1|152/774-1|152/775-1|152/776-1|152/777-1 FUGG) and the Federal Ministry of Education and Research (BMBF). We also thank the Advanced Light and Fluorescence Microscopy (ALFM) Facility at the Centre for Structural Systems Biology (CSSB), in particular Tim Laugks and Roland Thünauer, for support with light microscopy image acquisition.

## Author contributions

J.H. conceived the project and – with contributions by F.O., M.R.J., L.E.F., R.R., U.L. & K.G. – designed the experiments. F.O. & J.H. performed the experiments. F.O., M.R.J. & J.H. – with contributions by Y.M., C.A.F., L.E.F., V.P. & K.G. – analysed the data. M.E., B.L. & F.W. contributed monoclonal antibodies. J.H. wrote the manuscript with contributions by F.O., M.R.J., L.E.F., R.R., V.P. & K.G.

## Ethics declaration

The authors declare no competing interests. L.E.F. is currently an employee of F. Hoffmann—La Roche Ltd. The presented work was conducted prior to her employment, and this had no influence on the design, analysis, interpretation or reporting of the results herein.

All animal experiments were conducted in accordance with the relevant institutional guidelines and complied with European and German legislation governing the use of animals for scientific purposes. Mouse immunizations were approved by the local Animal Ethics Committee of the Government of Upper Palatinate (Regensburg, Germany; approval no. 54-2532.4-04/14).

---

**Extended Data Fig. 1.**
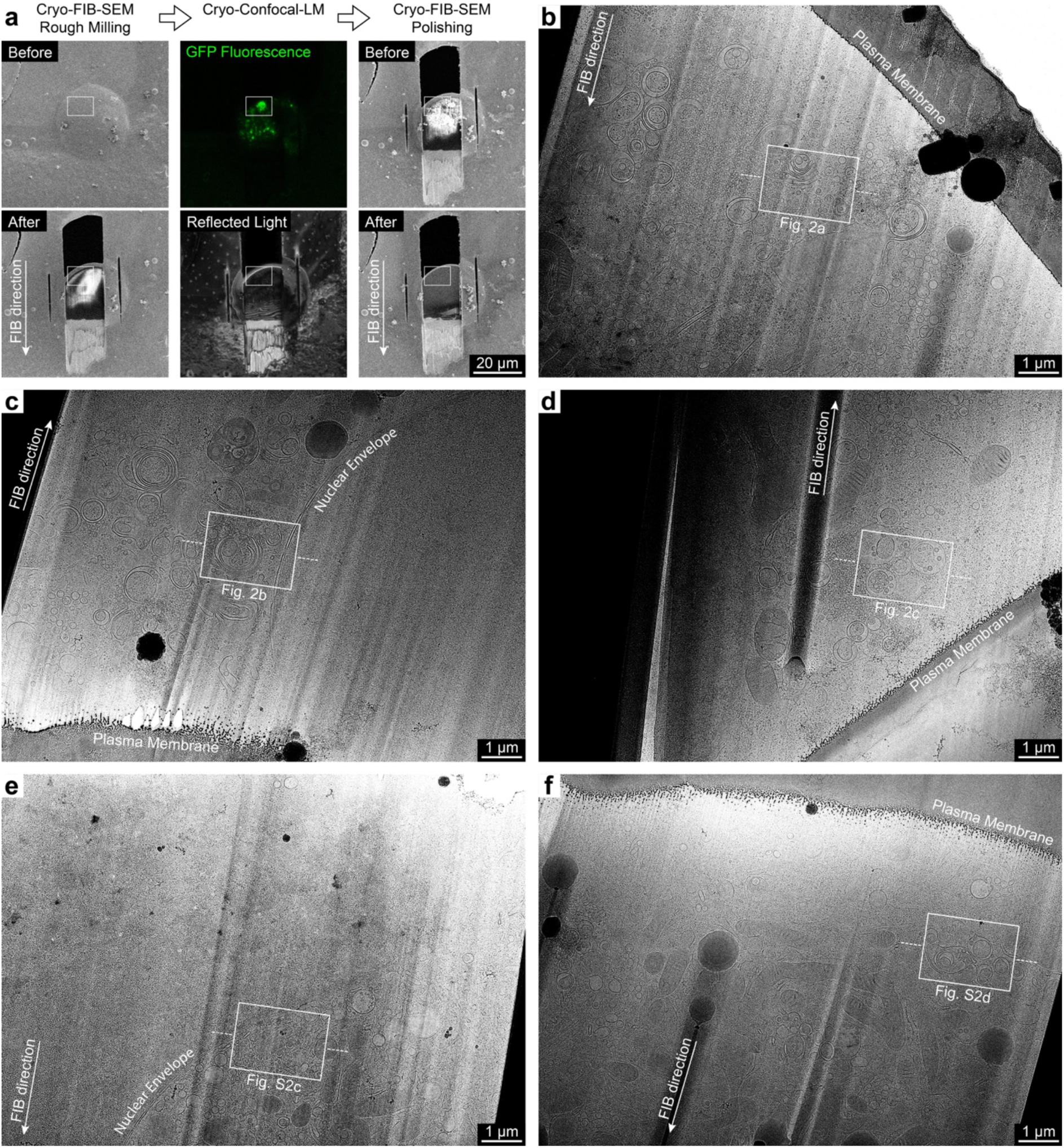
Cellular context of tomogram sites. **a)** Cryo-CLEM sample preparation: using a cryo-FIB-SEM microscope, a vitrified cell was initially thinned down to a lamella of 600 nm thickness (left). The sample was subsequently transferred to a confocal cryo-microscope to record the GFP signal in fluorescence mode and the sample topology in reflection mode. The figure shows maximum intensity projection images (centre). The sample was then returned to the cryo-FIB-SEM microscope for final thinning to 290 nm thickness and removal of ice contamination that had accumulated on the lamellae during sample transfer (right). The position of the tomogram presented in Fig. 1c is indicated with a rectangle. **b-f)** Projection micrographs showing the cellular context of high-magnification tomograms from cryo-lamellae of infected Vero cells presented in Fig. 2a**-c** **(b-d)** or infected SW13 cells presented in **Extended Data Fig. 2c-d (e-f)**. Tomogram positions are indicated with rectangles, and the tomographic tilt axes are indicated with dotted lines.

**Extended Data Fig. 2.**
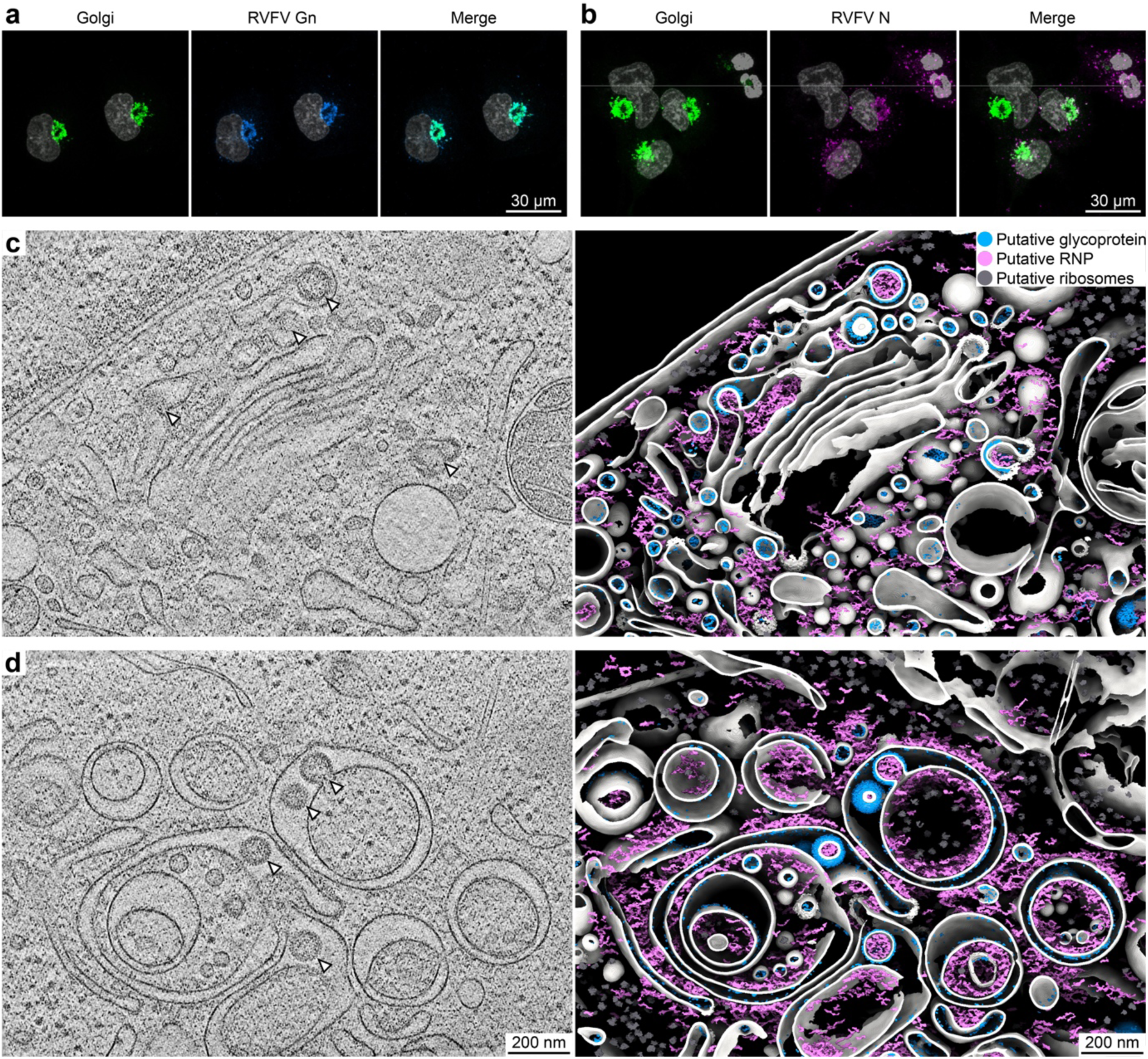
RVFV assembles in the Golgi apparatus of infected SW13 cells 16 h after infection. **a)** Colocalisation of a live Golgi marker (baculovirus-transduced GFP-tagged polypeptide N-acetylgalactosaminyltransferase 2) with immunofluorescently stained RVFV envelope glycoprotein Gn; DAPI in grey. **b)** Colocalisation of the same live Golgi marker with immunofluorescently stained RVFV nucleoprotein N; DAPI in grey. **c)** Intact Golgi stack harbouring RVFV budding intermediates of approximately 110 nm diameter near the nuclear envelope (upper left corner). **d)** Golgi-derived membrane structures harbouring RVFV budding intermediates. Left: virtual slices through electron cryo-tomograms. Arrowheads indicate immature envelopes. Right: three-dimensional rendering of the tomograms. The broader cellular context of these fields of view is shown in **Extended Data Fig. 1e,f**. The orientation of the tomographic tilt axis was horizontal.

**Extended Data Fig. 3.**
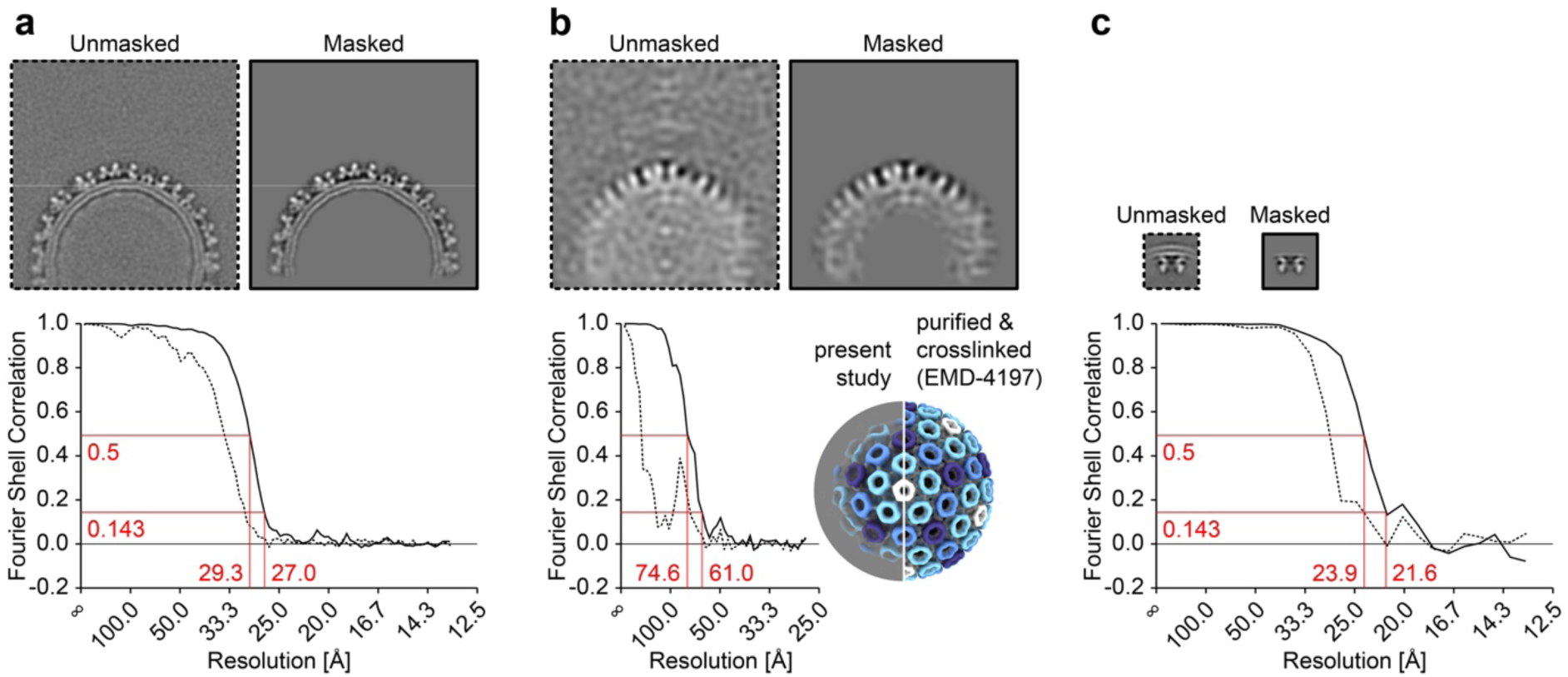
Gold-standard Fourier shell correlation (FSC) for our sub-tomogram averages. **a)** FSC curves for the unmasked (dotted line) and masked (continuous line) vertex structure of the average immature envelope, as shown in the above cross-sections. **b)** FSC curves for the unmasked (dotted line) and masked (continuous line) vertex structure of the average mature envelope, as shown in the above cross-sections. A surface rendering of the structure from the present study is compared to the high-resolution structure of purified and chemically crosslinked virions from a previous study^15^ (EMD-4197). **c)** FSC curves for the unmasked (dotted line) and masked (continuous line) structure of the average hexameric envelope precursor from small unilamellar vesicles, as shown in the above cross-sections. Red lines indicate resolution estimates for two standard FSC cutoffs.

**Extended Data Fig. 4.**
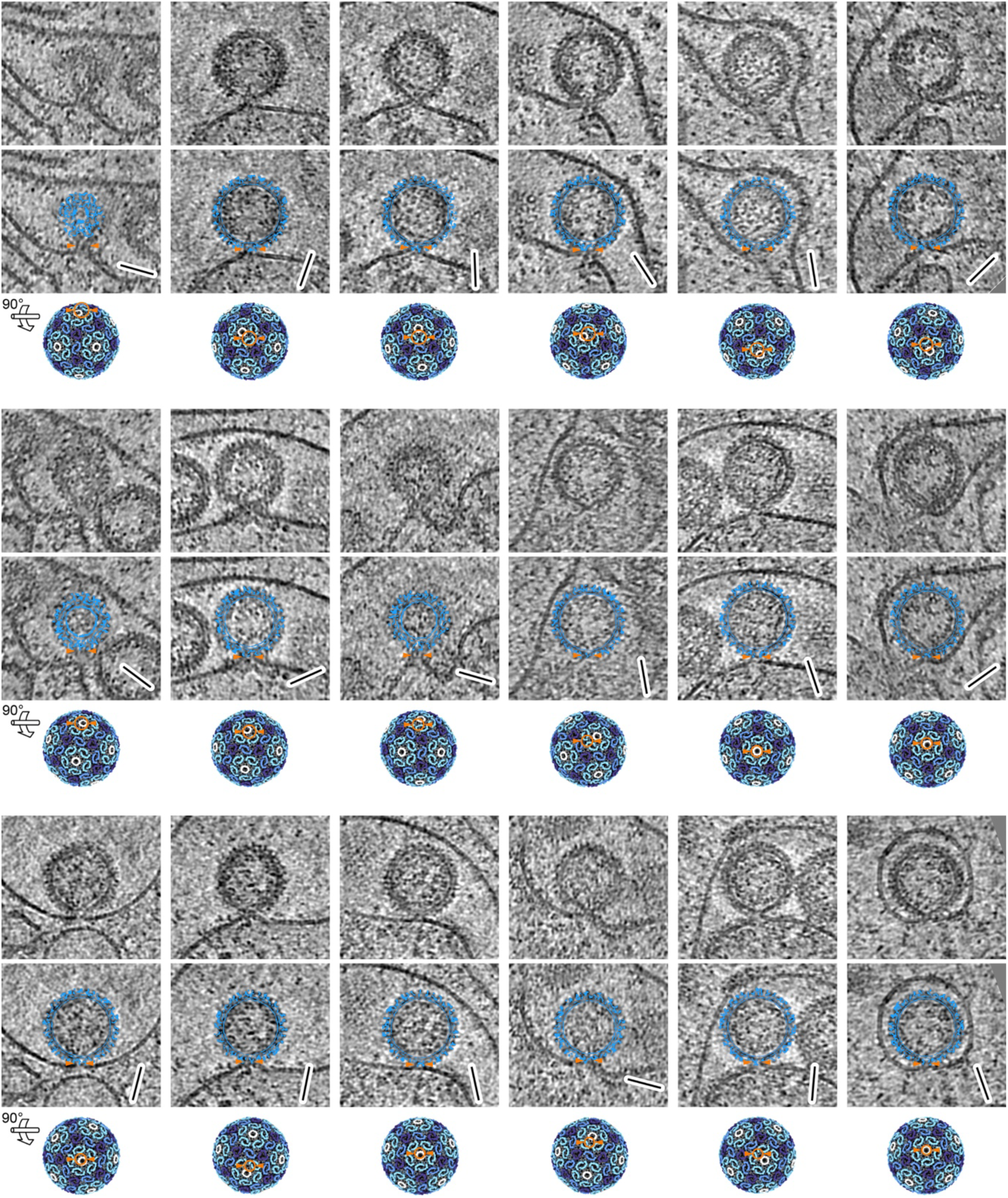
Budding neck mapping onto the average immature envelope structure. Corresponds to Fig. 6b. Virtual slices through electron cryo-tomograms showing budding necks at their widest positions of 18 late-stage budding virus particles that were used among others for averaging of the immature envelope structure. The average envelope was plotted back into the tomograms and is shown in blue. Budding necks are indicated by orange arrowheads on the tomogram slices and are mapped as circles onto the average envelope structure below. Slices are in the x/y planes of the tomograms, thus not consistently passing though the centres of the virus particles. Orientations of ‘Dancing scale bars’ of 50 nm length indicate the orientations of the respective tomographic tilt axes.

**Extended Data Fig. 5.**
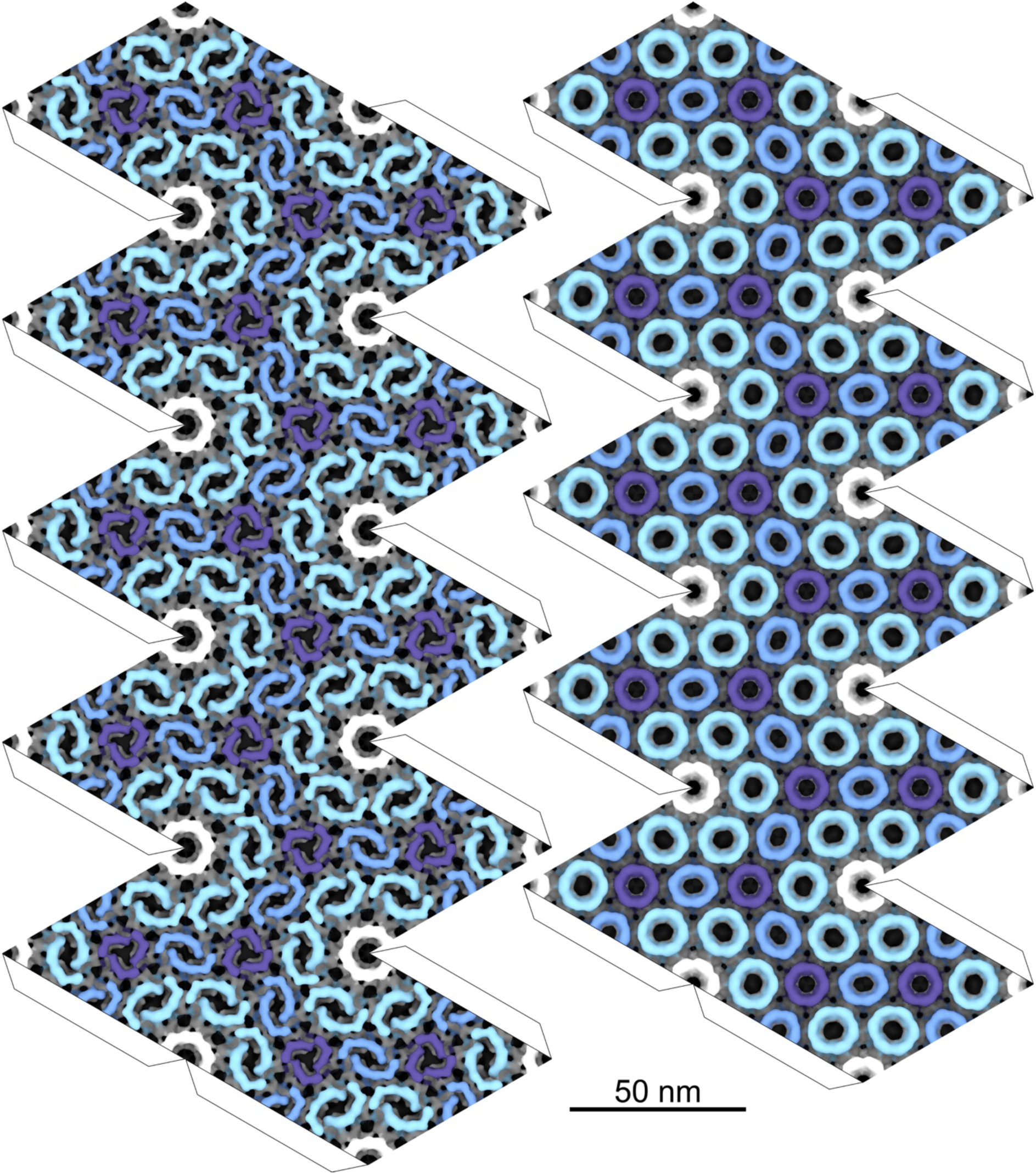
Paper models for immature and mature RVFV envelopes projected onto the surfaces of two icosahedra.

**Extended Data Fig. 6.**
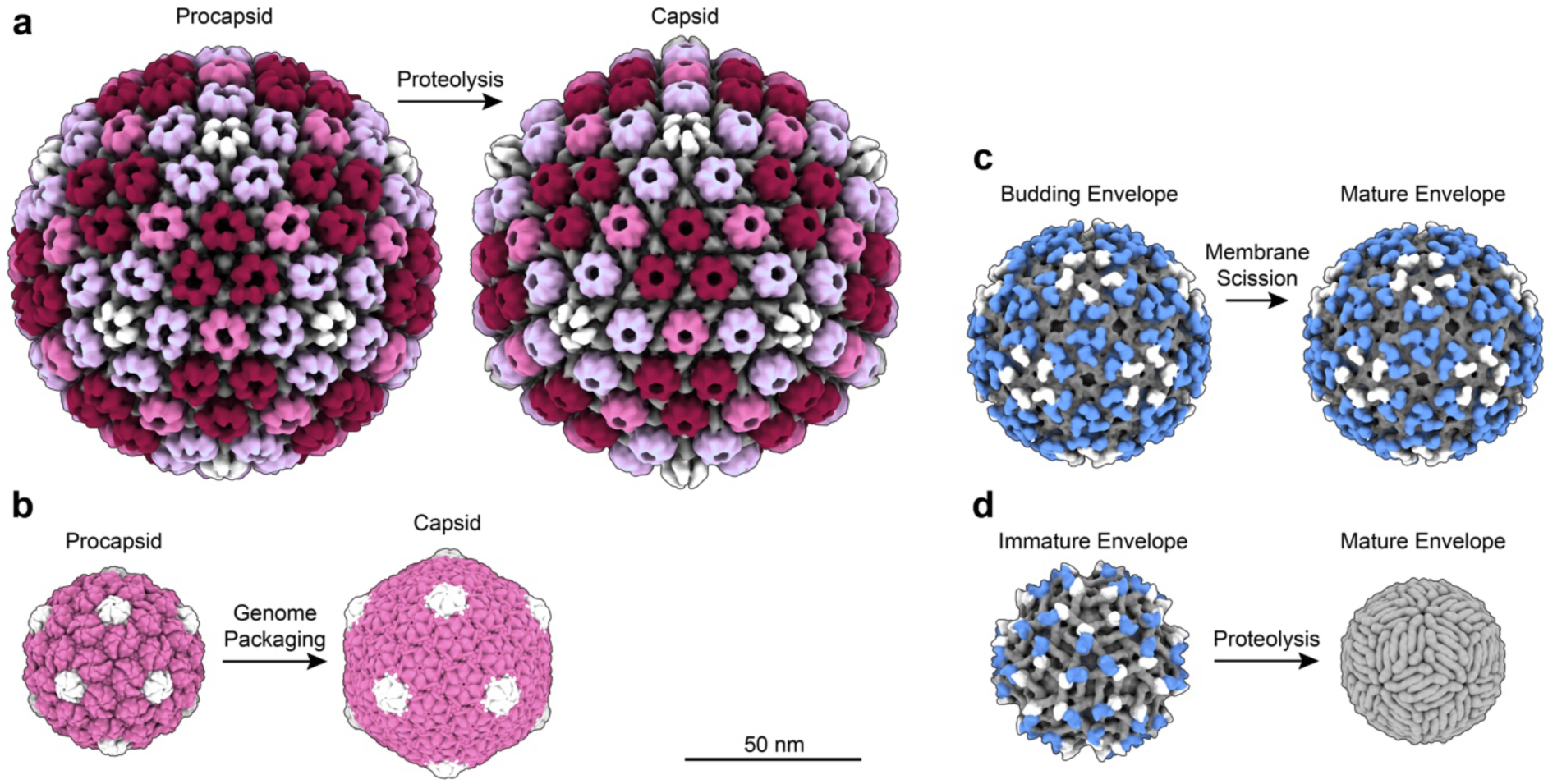
Structural maturation of other icosahedral viruses. **a)** Herpes simplex virus 1 procapsid (left) and capsid (right) with a triangulation number of *T* = 16 ^36^. Pentamers are shown in white, and hexamers are shown in shades of red; other capsid components are shown in grey. Proteolysis of the scaffold induces a structural transition of the hexamers from distorted to nearly perfect hexagonal shapes. **b)** Bacteriophage HK97 procapsid (left, PDB: 3E8K) and capsid (right, PDB: 1OHG) with a triangulation number of *T* = 7 ^68,69^. Pentamers are shown in white, and hexamers are shown in red. Genome packaging induces a structural transition of the hexamers from an oblate to nearly perfect hexagonal shape. **c)** Chikungunya virus late-stage budding particle (left, EMD-26450) and mature virion (right, EMD-26446)^40^. Glycoprotein E2 is shown in white on the pentamers or in blue on the hexamers; glycoprotein E1 is shown in grey. The envelope has a triangulation number of *T* = 4. Note that the structural building blocks are likely trimers, not the pentamers or hexamers. **d)** Zika virus immature particle (left, EMD-8508) and mature virion (right, EMD-8116)^70,71^. The Pr peptide is shown in white on the pentamers or in blue in other positions; glycoprotein E is shown in grey. Maturation involves a structural rearrangement of the envelope proteins and release of the Pr peptide upon proteolytic cleavage. The arrangement of envelope glycoproteins does not strictly comply with *T* = 3 symmetry, as there are no canonical hexamers.

## Notes

### Competing Interest Statement

The authors have declared no competing interest.

